# The NS5 polymerase domain of yellow fever virus regulates susceptibility to type I interferon responses in hepatocytes

**DOI:** 10.64898/2026.12.22.776167

**Authors:** Scott R. Adams, Maxime Chazal, Léa Vendramini, Anna E. Tseng, Clairette Kirezi, Devin Kenney, Giulia Unali, Jiayu Zhang, Elizabeth C. Chavez, John H. Connor, Mohsan Saeed, Jennifer J. Schlezinger, Alexander Ploss, Nolwenn Jouvenet, Florian Douam

**Affiliations:** Department of Virology, Immunology and Microbiology, Boston University Chobanian and Avedisian School of Medicine, Boston, MA; National Emerging Infectious Diseases Laboratory, Boston University, Boston, MA; Institut Pasteur, Université Paris Cité, CNRS UMR 3569, Virus adaptation and spillover Unit, Paris, France; Department of Biochemistry and Cell Biology, Boston University Chobanian and Avedisian School of Medicine, Boston, MA; Department of Molecular Biology, Princeton University, Princeton, NJ; Department of Environmental Health, Boston University School of Public Health, Boston, MA; Division of Materials Science and Engineering, Boston University College of Engineering, Boston, MA

## Abstract

The viral determinants of liver pathogenesis during yellow fever virus (YFV) infection remain incompletely understood. Here, we leverage a model of human hepatocytes (HepaRG cells) and genetically diverse YFV strains to identify some of these determinants. HepaRG cells are permissive to YFV and recapitulate attenuation of the YFV-17D vaccine strain. Notably, the East African Sudan strain replicates to higher levels than the West African Asibi and Dakar strains and more robustly restricts type I interferon (IFN) signaling in infected foci. Type I IFN blockade abolishes these fitness differences, highlighting their dependence on strain-specific susceptibility to type I IFN. YFV NS5 is a dominant mediator of this susceptibility, since introducing 17D, Dakar, or Asibi NS5 into Sudan attenuates Sudan, and type I IFN blockade abrogates these fitness differences. While the NS5 methyltransferase domain antagonizes type I IFN signaling through K6 ubiquitination, abrogating ubiquitination (K6R) moderately attenuates virulent strain replication. Sudan-K6R retains an NS5-dependent fitness advantage over 17D-K6R and remains highly competent at blunting IFN-stimulated responses in infected cells. However, in an ISRE reporter assay, overexpressed 17D NS5 and Sudan NS5-K6R antagonize type I IFN signaling to a similar extent, suggesting that Sudan NS5 modulates type I IFN susceptibility through additional mechanisms. Lastly, we identified the NS5 RNA-dependent RNA polymerase (RdRp) domain as the determinant of strain-specific fitness and IFN signaling inhibition in infected foci, with residue 901 mediating 17D attenuation. We propose that NS5 RdRp regulates YFV susceptibility to type I IFN independently of its effects on infectious particle production.

## INTRODUCTION

Yellow fever virus (YFV) is a mosquito-borne orthoflavivirus and the etiologic agent of yellow fever (YF), a disease endemic to tropical and subtropical Africa and South America(1). Severe YF presents symptoms including jaundice, hemorrhage, multi-organ failure, and shock and has a case fatality rate of 20-60%(1–3). YFV was first isolated in 1927 from the blood of a Ghanaian man named Asibi(4). The resulting strain, designated YFV-Asibi (hereafter Asibi), was extensively passaged *in vitro*, giving rise to the live-attenuated YFV-17D vaccine (hereafter 17D)(5, 6), one of the most effective vaccines ever developed(1, 7). However, lapses in vaccine coverage have led to resurgences of YFV outbreaks in Africa and South America, where current projections estimate roughly 200,000 infections and 30,000 deaths per year(1, 2, 8, 9). Shortages in vaccine stocks, vector expansion, and urbanization have presented challenges for vaccination efforts(1, 10, 11), resulting in an estimated 500 million persons at risk of YFV infection worldwide(9). These challenges, coupled with a lack of licensed antivirals and the fact that YFV eradication is precluded by its circulation in primate reservoirs(1), underscore the need for continued research to inform the development of improved preventive and therapeutic strategies.

YF symptoms range from mild febrile illness to fatal hemorrhagic fever(1). In severe cases, lesions are observed across multiple visceral tissues, with the liver serving as the main target organ in humans and non-human primates. Hepatic pathology is characterized by widespread hepatocytic lesions consisting of apoptotic hepatocytes that co-localize with intense viral antigen staining and a relative absence of local inflammation(12–20). This association between viral antigen and hepatic lesions suggests that direct hepatocyte infection and death is a key driver of YF disease severity. Extensive viral replication in hepatocytes is observed in fatal outcomes(14, 18), supporting a strong association between YFV replicative fitness in hepatocytes and overall virulence. This fitness is influenced by the ability of YFV to antagonize interferon signaling in infected cells, a key determinant of virulence(21). Mechanistically, the YFV non-structural protein 5 (NS5) methyltransferase (MTase) domain binds human STAT2, thereby blocking interferon-stimulated gene factor 3 (ISGF3)-mediated induction of IFN-stimulated genes (ISGs) in human cells while murine cells remain refractory to infection(21–24). Further, 17D/Asibi comparative studies, in both cell lines and small animal models, identified mutations in the viral proteins E, NS2A, and NS2B, along with enhanced induction of innate responses in 17D-infected hepatocytes, as determinants of attenuation(25–29).

However, the predominant focus on comparisons between Asibi and 17D has limited our understanding of the determinants driving YFV fitness in hepatocytes. Asibi has long served as the reference wild-type (WT) strain, with few studies including the closely related DakH1279 strain (hereafter Dakar)(20, 26). Sequencing analyses classify YFV into 7 genotypes(30–33), with strains differing by up to 244 amino acids (aa) (7.22%)(31, 33). In contrast, Dakar and 17D differ from Asibi by just 28 and 32 aa, respectively(34, 35). Notably, variation in virulence among WT YFV strains has long been documented in non-human primate (NHP) studies(36–38) and is reflected in variable case-fatality rates in humans(1). Together, these observations underscore a critical knowledge gap in our understanding of how genetic diversity across WT strains affects YFV fitness in hepatocytes.

Here, we leveraged a collection of African YFV strains to discover determinants of YFV fitness in hepatocytes. Given the central role of innate immune responses in shaping YFV replication kinetics in the liver, we established a model of YFV infection using HepaRG cells, an immunocompetent, non-transformed hepatoma progenitor cell line capable of differentiating into primary-like hepatocytes and biliary-like cells(39–45). HepaRG cells supported replication of Asibi, Dakar, and the genetically divergent Sudan 2003 (hereafter Sudan), and recapitulated 17D attenuation. However, while Sudan exhibited the highest replicative fitness, this advantage, relative to other strains, was abrogated when type I IFN responses were inhibited. While NS5 was the primary determinant of this differential susceptibility to type I IFN responses, a mutation in the NS5 MTase known to abrogate NS5’s type I IFN antagonism (K6R) had only a modest impact on virulent strain replication. Most notably, Sudan-K6R conserved a significant replication advantage over 17D-K6R and remained highly competent in blunting ISG expression in infected cells. 17D and Sudan NS5-K6R did not show a differential ability to antagonize type I IFN signaling, underscoring that Sudan NS5 regulates type I IFN susceptibility through additional mechanisms. In line with this, we identified the NS5 RNA-dependent RNA polymerase domain (RdRp) as the critical determinant of strain-specific replication fitness in HepaRG cells. Together, we propose that NS5 RdRp regulates YFV susceptibility to type I IFN through a previously uncharacterized mechanism independent of its impact on infectious particle production.

## RESULTS

### HepaRG cells model 17D attenuation and reveal fitness differences among genetically divergent strains of YFV

Our understanding of the determinants governing YFV replicative fitness has been limited by the predominant focus on comparisons between 17D and Asibi, and the paucity of scalable models of hepatocytes. We sought to address these limitations using a collection of infectious YFV clones, some previously described(26), and a surrogate model of primary human hepatocytes, known as HepaRG cells(39–45) (**Fig. S1A**), reasoning that the inclusion of strains better reflecting the genetic diversity of WT virus may reveal additional factors governing viral fitness in hepatocytes. Since HepaRG cells have not previously been characterized as a model of YFV infection, we first assessed their permissiveness with three genotype V strains (17D, Asibi, Dakar) and the genetically divergent genotype II Sudan 2003 strain (Sudan) (**Fig. 1 A-B**). When infected at a multiplicity of infection (MOI) of 0.1 and 0.01, infectious particles in cell supernatants increased from 0-48 hours post-infection (hpi) (**Fig. 1C-D**), indicating that HepaRG cells are permissive to YFV infection. The Sudan strain exhibited the highest replicative fitness, reaching higher titers by 48 hpi and maintaining this advantage throughout infection, followed by Asibi and Dakar. In contrast, 17D exhibited the lowest replicative fitness in HepaRG cells, whereas in Huh7 cells, its fitness was comparable to that of the other strains at an MOI of 0.1 and exceeded that of all the other strains at an MOI of 0.01 (**Fig. 1E-F**). Viral cytopathic effect (CPE) was evident in HepaRG cells by 120 hpi for all virulent YFV strains, but not 17D (**Fig. S1B**). Notably, Sudan growth kinetics closely resembled those of related genotype II and III isolates in HepaRG cells, suggesting that it is a representative model of virulent YFV (**Fig. S1C-D)**. Collectively, unlike Huh7 cells, HepaRG cells model 17D attenuation and reveal fitness differences among WT strains of YFV.

**Figure 1.**
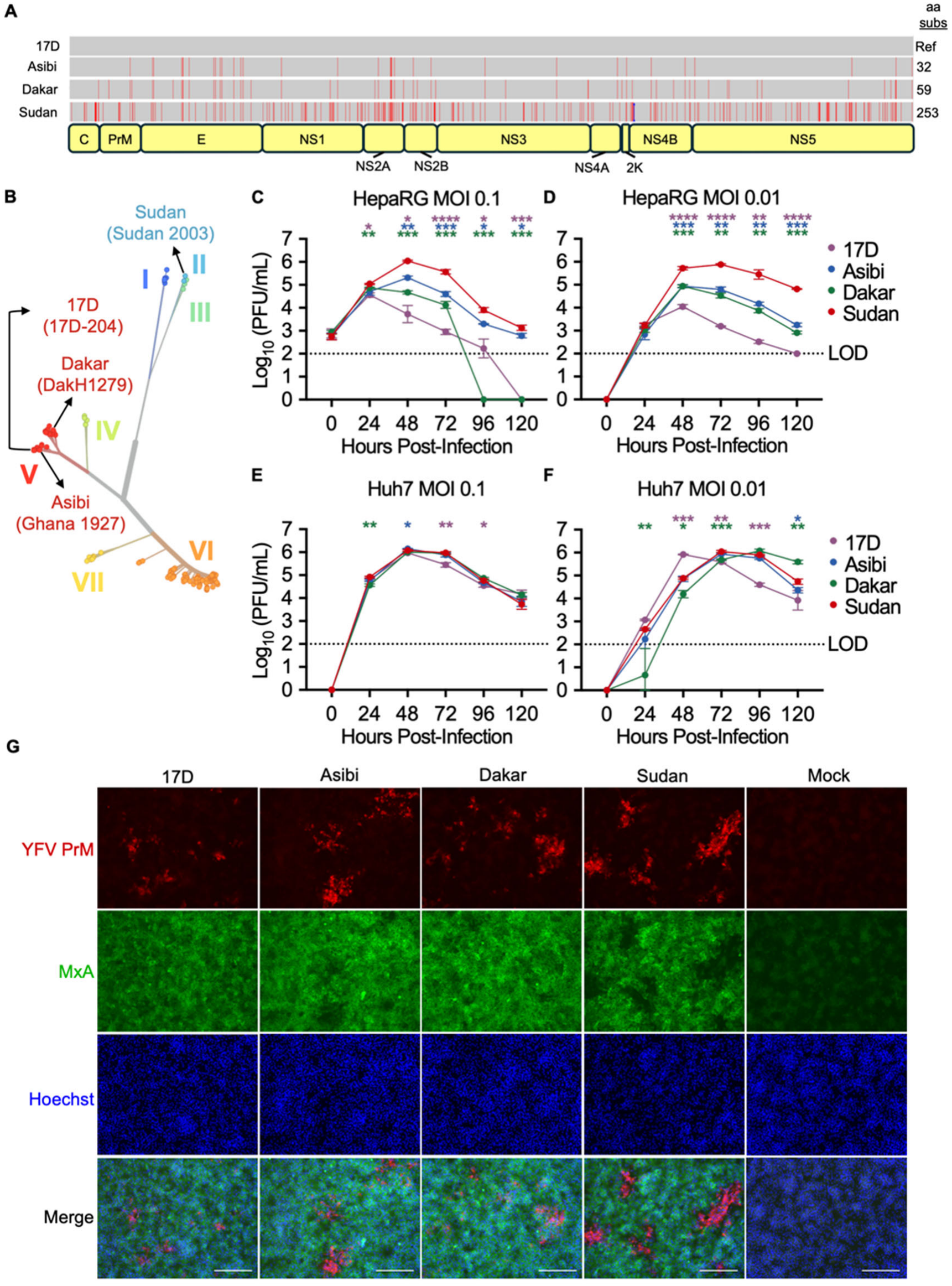
HepaRG cells recapitulate 17D attenuation and reveal fitness differences among genetically divergent strains of YFV. **(A)** Multiple sequence alignment displaying amino acid differences between YFV 17D, Asibi, Dakar (DakH1279), and Sudan (Sudan 2003), with 17D serving as the reference sequence. (**B**) Unrooted phylogenetic tree displaying relatedness of the YFV 17D, Asibi, Dakar, and Sudan strains. Genotypes are color-coded and indicated by Roman numerals. Graphic generated using Nextstrain. (**C-F**) Growth curves showing infectious particle release from YFV-infected cells over time in HepaRG cells (**C** and **D**) and Huh7 (**D** and **F**) post-infection with the indicated YFV strains at MOI = 0.1 (**C**, **E**) or 0.01 (**D**, **F**). (**G**) Representative immunofluorescence images for YFV PrM (red), MxA (green), and nuclei (blue) 48 hpi at MOI = 0.01 in HepaRG cells. Scale bars represent 300 μm. Two-way ANOVA with Dunnett’s multiple comparisons test (****P ≤ 0.0001, *** P ≤ 0.001, ** P ≤ 0.01, * P ≤ 0.05), with Sudan as the control group (**C**-**F**).

### YFV strain-specific fitness differences are mediated by Type I IFN responses in HepaRG cells

Given the importance of IFN responses in restricting YFV infection, we stained infected HepaRG cells at 48 hpi for the type I and III IFN-induced MxA. Sudan consistently established large infection foci, where robust exclusion of MxA, a conserved ISG(46), was apparent (**Fig. 1G**), while 17D established small infection foci without signs of MxA exclusion. Asibi and Dakar foci were larger than 17D, but exclusion of MxA was not as consistent or robust for either compared to Sudan. Because these differences suggested that IFN responses could drive YFV fitness differences in HepaRG cells, we blocked IFN signaling during infection using the Janus kinase signaling inhibitor Ruxolitinib (Rux) and the type I IFN receptor decoy B18R(47). Compared with the vehicle control, treatment with both 5μM Rux and 200ng/mL B18R largely diminished the differences in replicative fitness among YFV strains (**Fig. 2A-C**). These results were corroborated by immunofluorescence analysis at 48 hpi (**Fig. 2D**), which revealed that treatment with either Rux or B18R enabled all strains to spread throughout the cell monolayer in the absence of robust MxA expression, suggesting that type I IFN signaling is a major determinant of strain-specific differences in YFV replicative fitness in HepaRG cells.

**Figure 2.**
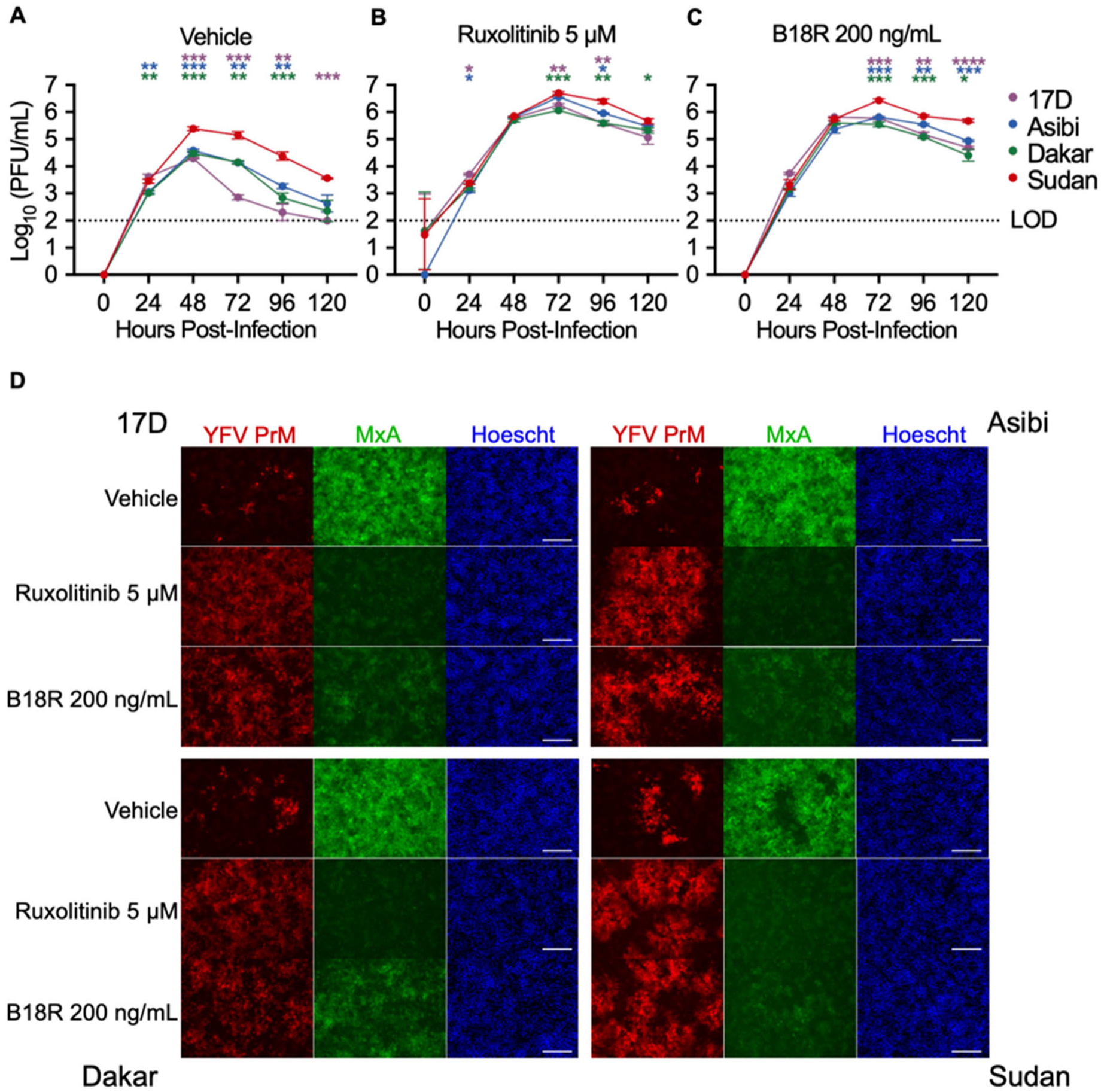
YFV strain-specific fitness differences are mediated by type I IFN responses in HepaRG cells. (**A**-**C**) Growth curves showing infectious particle release post-YFV infection in HepaRG cells (MOI = 0.01) treated with vehicle (**A**), 5μM Ruxolitinib (**B**), or 200 ng/mL B18R (**C**). (**D**) Representative immunofluorescence images for YFV PrM (red), MxA (green), and nuclei (blue) 48 hours post YFV infection at MOI = 0.01 in vehicle, 5μM Ruxolitinib, or 200 ng/mL B18R-treated HepaRG cells, organized into quadrants by strain. Scale bars represent 300 μm. Two-way ANOVA with Dunnett’s multiple comparisons test (****P ≤ 0.0001, *** P ≤ 0.001, ** P ≤ 0.01, * P ≤ 0.05), with Sudan as the control group (**A**-**C**).

### YFV NS5 contributes to strain-specific fitness differences in HepaRG cells through regulating susceptibility to type I IFN signaling

Our results show that type I IFN signaling is important for mediating YFV fitness differences in HepaRG cells, but the viral factor(s) contributing to these differences remained unknown. To identify these viral determinants, we leveraged the contrasting replicative fitness of Sudan and 17D, the most and least fit strains, respectively, and generated Sudan/17D chimeric viruses (S/17D) to assess the attenuating effects of 17D-derived genes in the Sudan genetic background. We adopted an unbiased approach, replacing each Sudan gene with its 17D counterpart (**Fig. 3A**), because amino acid differences between Sudan and 17D are distributed across the polyprotein (**Fig. 1A**). Sudan viruses carrying 17D NS2A (S/17D NS2A) or NS5 (S/17D NS5) were the only significantly attenuated chimeras relative to WT Sudan (**Fig. 3B-C, Fig. S2A**), with S/17D NS5 showcasing a more prominent 17D-like phenotype as defined by a low number of infection foci without notable MxA inhibition at 48 hpi (**Fig. S2B**). S/17D E only showed a trend towards attenuation in this model.

**Figure 3.**
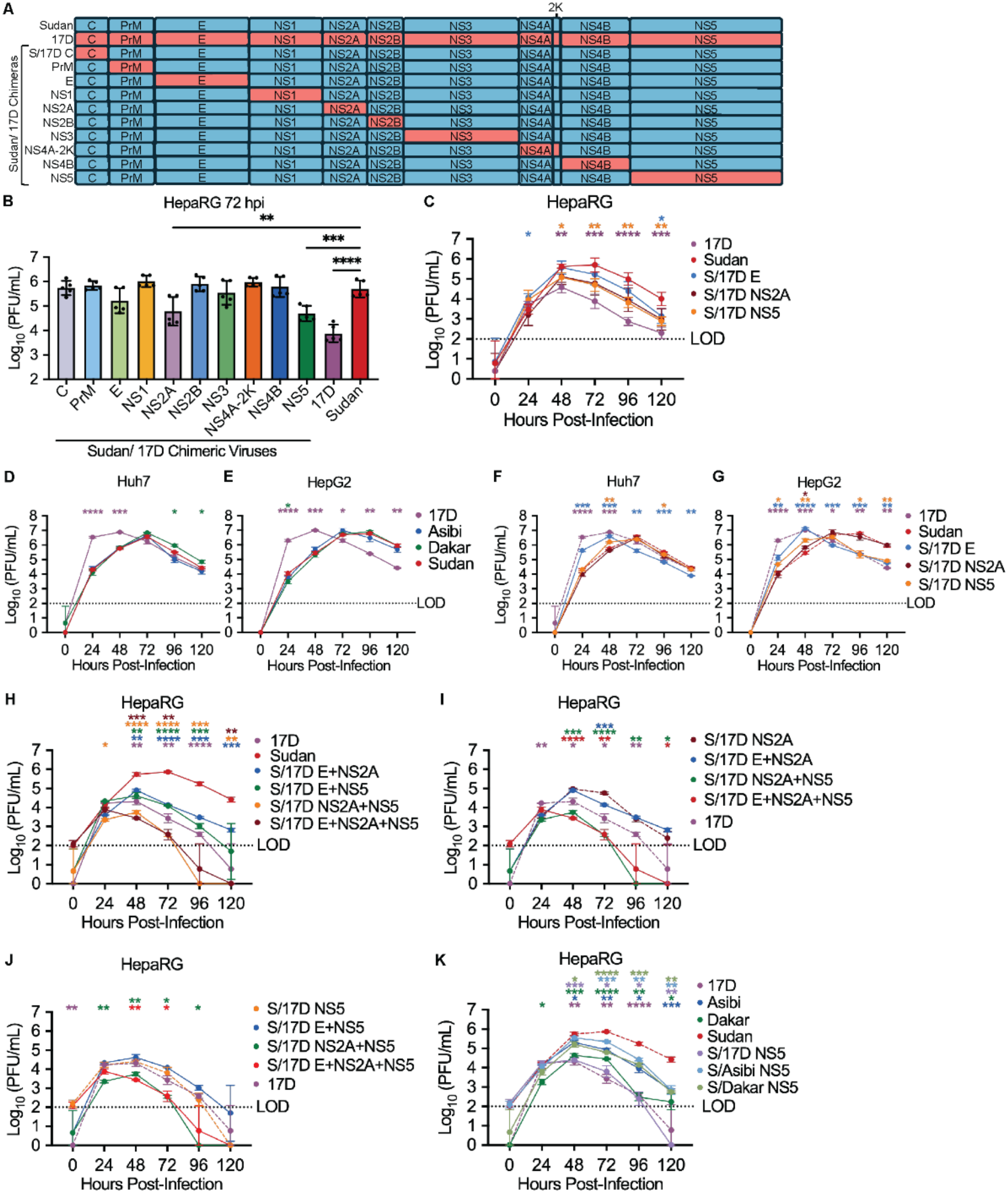
NS5 contributes to fitness differences among genetically divergent strains of YFV in HepaRG cells. (**A**) Graphical representation showing chimeric Sudan/17D (S/17D) YFVs generated and used for infections in **B-G**. Sudan proteins represented in blue and 17D proteins in red. (**B**) Quantification of infectious particle release 72 hours post-YFV infection in HepaRG cells, with viruses indicated on the x-axis. (**C**) Full growth curve showing infectious particle release post-infection with YFV 17D, Sudan, and attenuated S/17D chimeras in HepaRG cells. (**D**-**E**) Growth curves showing infectious particle release post-infection with 17D, Asibi, Dakar, and Sudan in Huh7 (**D**) and HepG2 (**E**). (**F-G**) Growth curves showing infectious particle release post-infection with 17D, Sudan, and attenuated chimeric viruses in Huh7 (**F**) and HepG2 (**G**). 17D and Sudan growth curves from **D-E** are shown as dotted lines in **F-G** for comparison purposes. All infections and PFU quantifications for **D-G** were run in parallel. (**H-J**) Growth curves showing infectious particle release post-infection with 17D, Sudan, and chimeric Sudan viruses carrying different combinations of attenuating 17D genes, as indicated. (**K**) Growth curve showing infectious particle release post-infection with 17D, Asibi, Dakar, Sudan, and chimeric Sudan viruses carrying Asibi, Dakar, or 17D NS5 in HepaRG cells. 17D and Sudan growth curves from **H** are shown in **I-K** as dotted lines for comparison purposes. All infections and PFU quantifications for **H-K** were run in parallel. All infections for **B-K** were performed using MOI = 0.01. One-(**B**) or Two-way (**C-K**) ANOVA with Dunnett’s multiple comparisons test (****P ≤ 0.0001, *** P ≤ 0.001, ** P ≤ 0.01, * P ≤ 0.05), with Sudan as the control group.

Since exchanging divergent viral proteins can perturb fundamental processes of viral replication, we tested whether S/17D NS2A and S/17D NS5 attenuation observed in HepaRG cells is recapitulated in Huh7 and HepG2 cells. Huh7 and HepG2 cells exhibit diminished cell-intrinsic antiviral responses(48) and differences in RNA sensing pathways(49), respectively, when compared to primary human hepatocytes (PHH), and neither of these cell lines recapitulates YFV-17D attenuation(26, 50). Compared with Sudan, growth of S/17D NS2A and S/17D NS5 was not blunted in Huh7 or HepG2 (**Fig. 3D-G**), indicating that their attenuation in HepaRG cells is not due to an intrinsic replication defect. Of important note, this experiment and many that follows were performed head-to-head, with all mutant and parental viruses tested in parallel. Because plotting the growth kinetics of every virus on a single graph would be difficult to read, growth curves from these experiments are divided across multiple panels, as in Fig. 3D-G. Data shown in more than one panel are drawn as dotted lines to allow direct comparison with the newly presented curves (solid lines). This information, where applicable, is conveyed in figure legends.

Interestingly, although not a primary target of YFV infection, Sudan and Asibi were relatively attenuated in primary human dermal fibroblasts compared to 17D and, to a lesser extent, Dakar. S/17D E and S/17D NS5, but not S/17D NS2A, fully recapitulated 17D fitness in this model, confirming the role of NS5 as a determinant of viral fitness in a different immune-competent cell type (although not modeling 17D attenuation) (**Fig. S2 C-D)**.

While replacement of Sudan NS2A or NS5 with the 17D counterparts reduced Sudan fitness, neither fully attenuated Sudan to the level of 17D. When HepaRG cells were challenged with chimeric Sudan viruses carrying different combinations of attenuating 17D genes (E, NS2A and/or NS5), all were significantly less fit compared to WT Sudan (**Fig. 3H**). However, adding 17D E to S/17D NS2A resulted in a marginal fitness reduction (**Fig. 3I**), while adding 17D E to S/17D NS5 had no fitness impact (**Fig. 3J**). Significant attenuation below 17D levels was only observed when 17D NS2A and NS5 were jointly introduced into Sudan, with or without E (**Fig. 3H-J**).

We previously reported that introducing the 17D NS2A protein into the Asibi backbone promotes type I IFN response signatures in Huh7 cells resembling those induced by 17D(26). YFV NS5 is also a well-established antagonist of type I IFN signaling(21, 24) whose role in mediating strain-specific differences in YFV fitness remains unknown. We therefore chose to focus our subsequent studies on NS5, first asking whether NS5 also accounts for differences in replicative fitness among WT YFV. When Sudan NS5 was replaced by that of Asibi or Dakar (S/Asibi NS5 and S/Dakar NS5) both significantly blunted Sudan growth after 96h and 48h, respectively (**Fig. 3K**), highlighting that attenuation is not a specific feature of 17D NS5. Most notably, the attenuation phenotype of all three NS5 chimeras (S/17D NS5, S/Asibi NS5 and S/Dakar NS5) was ablated after Rux, or diminished after B18R treatment (**Fig. 4**), highlighting that NS5 drives fitness differences by regulating susceptibility to type I IFN signaling not only between Sudan and 17D, but also among WT YFVs.

**Figure 4.**
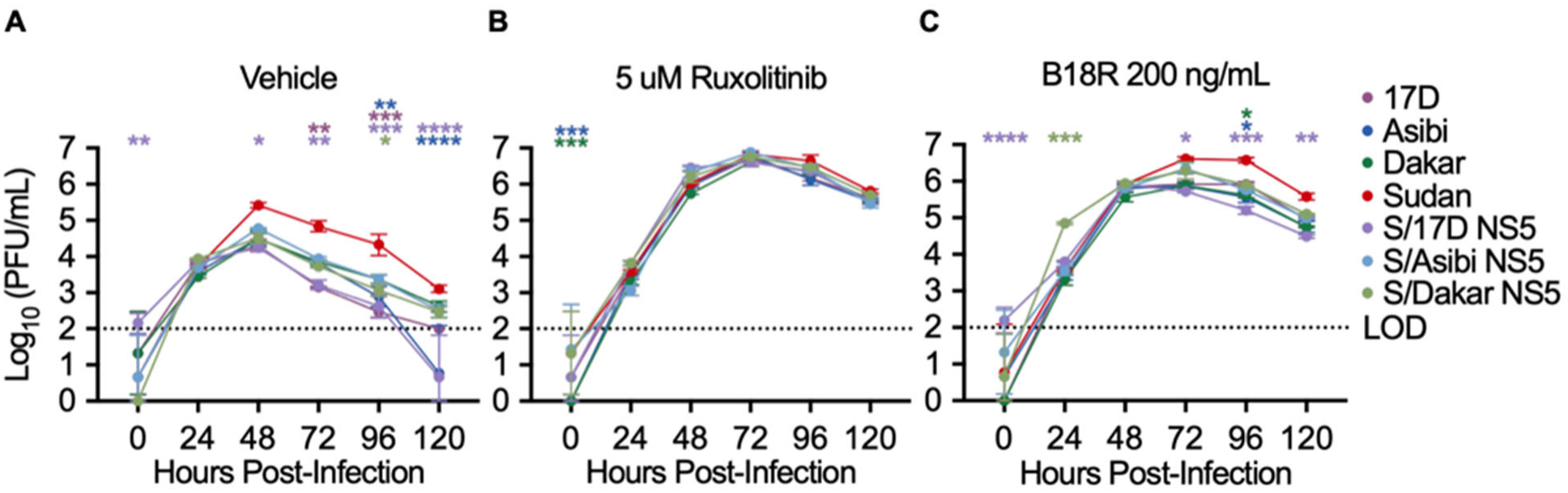
YFV NS5-mediated fitness differences are dependent on type I IFN responses in HepaRG cells. (**A**-**C**) Growth curves showing infectious particle release post-YFV infection in vehicle (**A**), 5μM Ruxolitinib (**B**), or 200 ng/mL B18R (**C**) treated HepaRG cells (MOI = 0.01). Two-way ANOVA with Dunnett’s multiple comparisons test (****P ≤ 0.0001, *** P ≤ 0.001, ** P ≤ 0.01, * P ≤ 0.05), with Sudan as the control group (**A**-**C**).

### The Sudan fitness advantage is preserved upon abrogating NS5 ability to sequester STAT2

NS5 is known to antagonize type I IFN signaling by binding and sequestering STAT2 through the conserved lysine 6 (K6) residue of the NS5 MTase domain(21–24). Particularly, substitution of the K6 residue with arginine (K6R) abolishes NS5-STAT2 interactions and thus ablates NS5-mediated antagonism of type I IFN signaling. To determine whether YFV fitness differences in HepaRG cells are dependent on NS5-STAT2 interaction, we generated a set of mutant viruses bearing the NS5 K6R substitution and compared their fitness. The K6R substitution reduced 17D fitness at 24 hpi only, likely because 17D is already heavily attenuated in HepaRG cells (**Fig. 5A**). However, while the K6R substitution resulted in a mild but significant attenuation of Asibi and Dakar at 24 (Dakar), 48, and 72 hpi (Asibi and Dakar), its impact on the fitness of Sudan was even more limited in comparison, and only significant at 24 hpi, despite Sudan being the most fit virus (**Fig. 5B-D**). When comparing infectious particle release among all of these viruses, the K6R substitution also did not normalize their fitness in HepaRG cells the same way Rux treatment did (**Fig. 5E, F, Fig. S3A, Fig. 2B**), and relative fitness differences across strains were conserved. Importantly, the Sudan NS5 K6R mutant was not attenuated to the level of 17D or S/17D NS5 viruses (**Fig 5G**), suggesting additional mechanisms of IFN evasion. Staining for YFV antigen and MxA at 48 hpi revealed that while the K6R substitution markedly reduced the size of infection foci, MxA was still robustly excluded from these foci (**Fig. 5H**). Collectively, this suggests that NS5 regulates strain-specific fitness and susceptibility to type I IFN through mechanisms complementary to the canonical K6-STAT2 axis.

**Figure 5.**
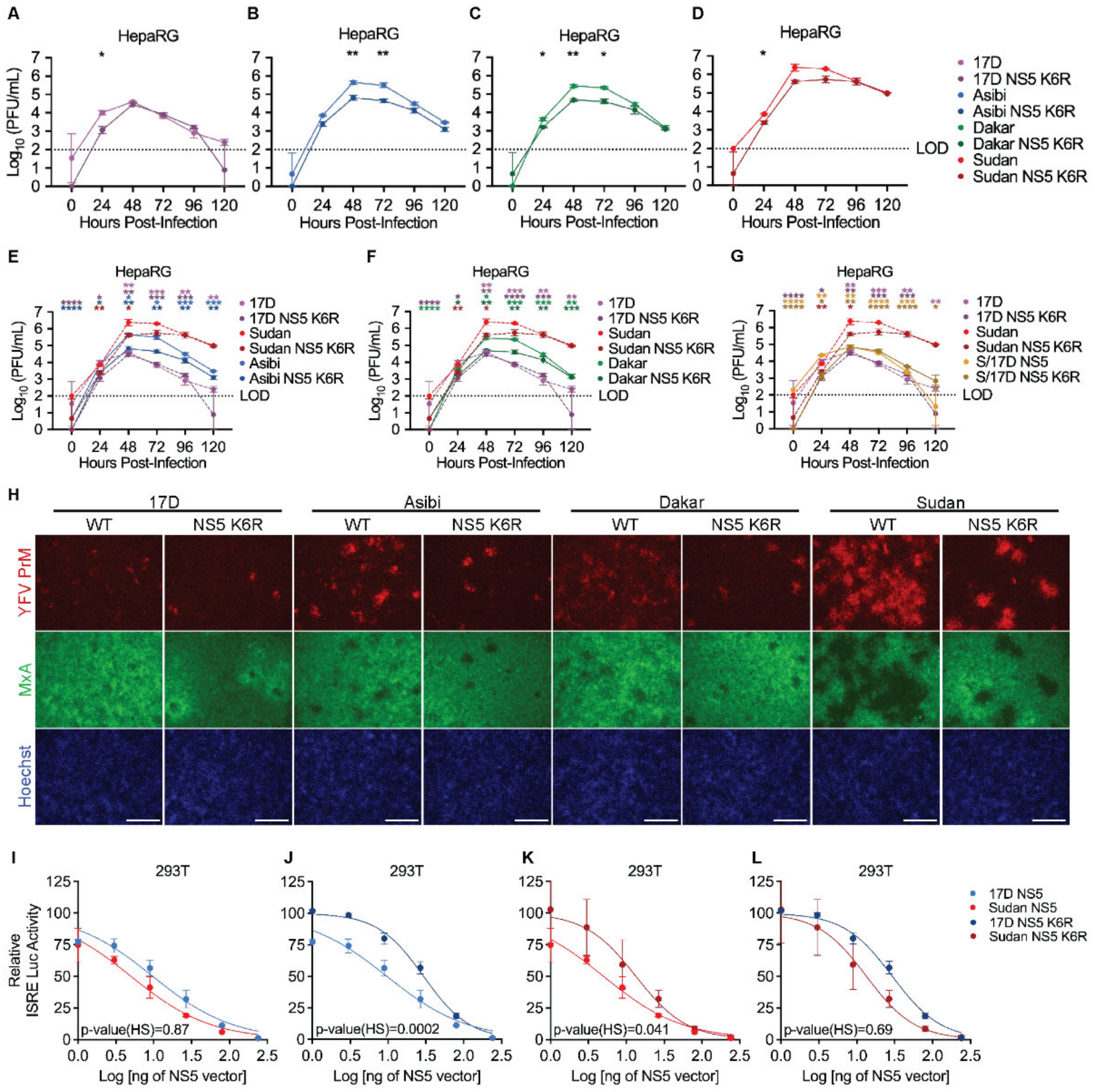
Sudan fitness advantage is independent of the STAT2-K6 axis in HepaRG cells. (A-D) Growth curves showing infectious particle release post 17D and 17D NS5 K6R (**A**), Asibi and Asibi NS5 K6R (**B**) Dakar and Dakar NS5 K6R (**C**) and Sudan and Sudan NS5 K6R (**D**) infection in HepaRG cells. (**E-G**) Comparison of 17D, 17D NS5 K6R, Sudan, and Sudan NS5 K6R infectious particle release (dotted lines) against Asibi and Asibi NS5 K6R (**E**), Dakar and Dakar NS5 K6R (**F**) or Sudan/ 17D NS5 and Sudan/ 17D NS5 K6R (**G**). Sudan, 17D, Sudan NS5 K6R, and 17D NS5 K6R growth curves from **A-D** are shown as dotted lines in **E-G** for comparison purposes. All infections and PFU (MOI = 0.01) quantifications for **A-G** were run in parallel. (**H**) Immunofluorescence showing YFV PrM, MxA, and nuclei (Hoechst) at 48 hpi in HepaRG cells layers infected with the indicated YFVs from the same experiments as (**A**-**G**). Scale bars represent 750 μm. (**I**-**L**) ISRE-Luc assays showing ISRE-driven luciferase expression after transfection of vectors expressing 17D NS5 and Sudan NS5 (**I**), 17D NS5 and 17D NS5 K6R (**J**), Sudan NS5 and Sudan NS5 K6R (**K**) in 293T cells treated with universal type-I IFN. (**L**) shows 17D and Sudan NS5 K6R data from (**J-K**) superimposed for comparison and analysis purposes. Two-way ANOVA with Šídák (**A-D**) or Dunnett’s (**E-G**) multiple comparisons tests (****P ≤ 0.0001, *** P ≤ 0.001, ** P ≤ 0.01, * P ≤ 0.05), with Sudan as the control group (**E-G**). Dose–response curves (**I-L**) for ISRE-luciferase activity were fitted by least-squares nonlinear regression to a normalized variable-slope inhibition model. Luciferase values were normalized to IFN-stimulated empty-vector controls (100%). Hill slopes were compared between proteins by extra sum-of-squares F test.

### 17D and Sudan NS5, regardless of the K6R substitution, similarly antagonize type I IFN signaling

To interrogate differences in IFN antagonism by 17D and Sudan NS5 alone, we cloned their NS5 sequences and K6R mutant counterparts into expression vectors. Following co-transfection at increasing doses with plasmids encoding luciferase downstream of an IFN-stimulated response element (ISRE) promoter in easy-to-transfect HEK 293T cells, we quantified luciferase as a proxy of ISRE induction after treatment with universal type I IFN (**Fig. S3B**). Because NS5 expression between 17D and Sudan was not uniform at each dose (**Fig. S3C**), we analyzed dose-dependent inhibition of luciferase activity using least-squares nonlinear regression and determined the Hill slope p-value as a proxy for assessing whether each protein uses a distinct mechanism of action to antagonize type I IFN signaling. We noted no difference in luciferase expression inhibition between 17D NS5 and Sudan NS5 (Hill slope p-value = 0.87; **Fig. 5I**). However, consistent with the literature(21, 24), K6R substitution significantly impaired IFN antagonism by both 17D and Sudan NS5 (Hill slope p-value = 0.0002 and 0.041, respectively; **Fig. 5J-K**), with an apparently smaller effect on Sudan NS5. Notably, unlike our infectious virus assay (**Fig. 5G**), we observed no differences between 17D and Sudan NS5-K6R in inhibiting ISRE activation (Hill slope p-value = 0.69) (**Fig. 5L**). Collectively, these findings suggest that NS5 mechanisms regulating susceptibility to type I IFN outside of the K6-STAT2 axis are not recapitulated by NS5 alone, and likely require additional components of the viral life cycle.

### The RdRP domain of YFV NS5 regulates strain-specific fitness differences in HepaRG cells

Our data suggest that NS5-mediated differences in YFV replicative fitness in HepaRG cells are governed by additional determinants beyond the K6-STAT2 axis. NS5 contains an MTase domain, which harbors the K6 residue, and an RdRP domain, which are joined by a conserved flexible linker (**Fig. 6A**). To determine which domain of NS5 is responsible for these fitness differences, we generated mutant Sudan viruses, in which the Sudan MTase and RdRP domains were exchanged with those from 17D and Dakar (**Fig. 6B**). We also replaced the MTase and RdRP domains of the S/Asibi NS5 mutant virus with those of 17D, noting that Asibi and 17D NS5 differ by only four amino acids, three of which are in the RdRP domain (**Fig. 6 A-C**), and S/Asibi NS5 had a multi-log fitness advantage over S/17D NS5. Fitness characterization was performed head-to-head with WT viruses and Sudan mutants carrying Asibi, Dakar, or 17D NS5 used as a reference (**Fig. 6D-E, Fig. S4A**). Sudan mutants harboring 17D and Dakar MTase were similarly fit compared to Sudan (**Fig. 6F**) and established similar infection foci size featuring robust MxA exclusion (**Fig. S4B**). This contrasted sharply with those harboring 17D and Dakar RdRp, which released significantly fewer particles from 48 hpi onward (**Fig. 6G**) and displayed reduced infection foci size (**Fig. S4B**). Notably, Sudan chimeras carrying 17D and Dakar RdRp also dramatically lost the ability to inhibit MxA expression in infected foci (**Fig. S4B**). Similarly, the 17D MTase had little fitness impact on S/Asibi NS5 or on MxA exclusion, while the 17D RdRP attenuated S/Asibi NS5 from 72 hpi onward and abrogated MxA exclusion (**Fig. 6H, Fig. S4B**). Collectively, these data suggest that the RdRP domain rather than the MTase domain defines NS5-mediated fitness differences among different strains of YFV in HepaRG cells.

**Figure 6.**
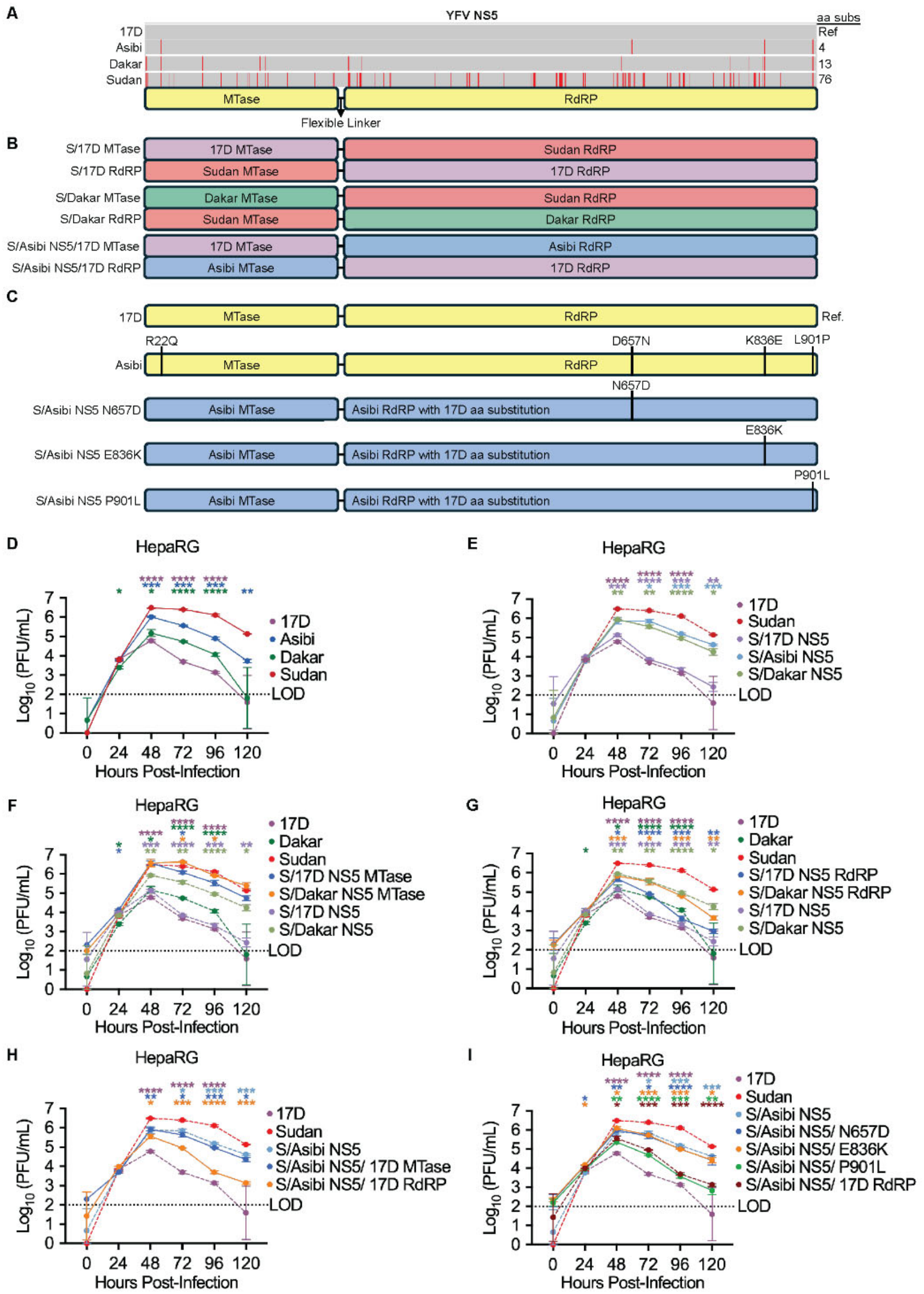
The RdRP domain regulates YFV NS5-mediated fitness differences in HepaRG cells. (**A**) Schematic showing the domains of YFV NS5 and a multiple sequence alignment delineating amino acid differences in NS5 proteins of 17D, Asibi, Dakar, and Sudan, with 17D NS5 serving as the reference. (**B**) Schematic representing chimeric viruses featuring strain-specific NS5 domain swaps. All NS5 domain chimeras were generated in the Sudan backbone. (**C**) Schematic showing amino acid differences between 17D and Asibi NS5, and chimeric Sudan viruses harboring Asibi NS5 (S/Asibi NS5) featuring single 17D-specific amino acid substitutions. (**D**-**I**) Growth curves showing quantification of infectious particle release in HepaRG cells after infection with WT YFVs (**D**), Sudan chimeras harboring 17D, Asibi, or Dakar NS5 (**E**), Sudan chimeras harboring 17D or Dakar MTase (**F**), Sudan chimeras harboring 17D or Dakar RdRP (**G**), S/Asibi NS5 harboring 17D MTase or RdRP (**H**), and S/Asibi NS5 harboring 17D-specific amino acid substitutions (**I**). Infections for **D**-**I** were run in parallel, and dotted lines featured in **E**-**I** are provided for comparison purposes. Two-way ANOVA with Dunnett’s multiple comparisons test (*P < 0.05, **P < 0.01, ***P < 0.001, ****P < 0.0001), with Sudan as the control group (**D**-**I**).

Finally, we sought to determine whether our model could identify individual amino acid residues within the RdRp domain of YFV NS5 that contribute to differences in replicative fitness in HepaRG cells. To do this, we took advantage of our S/Asibi NS5 mutant, which differs by only 3 amino acids compared to the attenuated S/Asibi NS5 carrying 17D RdRp, and swapped each amino acid within Asibi RdRp to match 17D RdRp. While the N657D and E836K substitutions had little impact on fitness, the P901L substitution attenuated S/Asibi NS5 to the level of S/Asibi NS5 carrying 17D RdRp (**Fig. 6I; Fig. S4C**), and nearly to the level of WT 17D, indicating that this amino acid is an important determinant of YFV 17D attenuation in our system. However, the specific determinants mediating NS5 RdRp-specific fitness differences among the WT strains of YFV in HepaRG cells are likely distinct, since all WT viruses harbor a proline at position 901.

## DISCUSSION

One hundred years after the isolation of Asibi and forty years after the sequencing of the 17D genome(35), the host-pathogen interplay defining YFV virulence and attenuation remains incompletely understood. Over the past twenty years and with the advent of virus reverse genetics, 17D/Asibi chimeras have unraveled E and, more recently, NS2A and NS2B as important determinants of 17D attenuation in hepatoma cell lines and in small animal models(25–29).

However, the experimental framework of prior studies has restricted our understanding of these determinants for several reasons. First, YFV genetic diversity extends beyond the 32 aa differences between 17D and Asibi, accounting for 5 genotypes differing by up to 244 aa (7.2%)(31, 33). While it remains undefined whether strain-based differences in virulence exist among humans due to sampling biases in case-based fatality rate statistics and diversity in the genetic background of human hosts, strain-based differences in virulence have been observed in animal models ^36-38^. Second, the liver has long been recognized as a primary target organ of YFV, where high levels of viral replication and tissue damage among hepatocytes are a central facet of pathogenesis. Yet, hepatocyte models have been limited to hepatoma cell lines that are partially immunodeficient and do not recapitulate 17D attenuation relative to WT strains. Huh7 cells exhibit well-documented deficiencies in innate immune responses associated with impaired IRF7-mediated signaling(48), while HepG2 cells more substantially diverge from primary human hepatocytes (PHHs) compared to HepaRG cells, which more closely recapitulate the transcriptomic and proteomic profiles of PHHs(44, 45).

In this study, we leveraged the genetic diversity of YFV and the physiological relevance of HepaRG cells to uncover previously unrecognized viral determinants of YFV liver pathogenesis. We found not only that HepaRG cells recapitulate a strain-specific fitness gradient spanning from a 17D attenuated phenotype to the enhanced fitness of Eastern African strains, including Sudan, over Dakar and Asibi, but also that these fitness differences are driven by distinct susceptibility to type I IFN. We identified NS5 as the major viral determinant defining this fitness gradient and susceptibility to type I IFN across strains: while introducing NS5 from 17D, Asibi and Dakar into Sudan did not impose any fitness cost on Sudan in the absence of IFN signaling, they all attenuated Sudan fitness only when IFN signaling was intact. YFV NS5 is a well-known antagonist of type I IFN signaling through IFN-dependent K6 ubiquitination of the MTase domain, which promotes NS5 binding to human STAT2 and sequestration of the ISGF3 complex(21–24). K6R substitution moderately reduced the replication fitness of Asibi and Dakar, but not that of Sudan or 17D, in HepaRG cells. Most notably, Sudan-K6R retains a significant fitness advantage over 17D-K6R, and this substitution did not prevent robust MxA inhibition in Sudan-infected foci. However, NS5-K6R from 17D and Sudan showed a similar ability to antagonize type I IFN signaling in an ISRE assay, suggesting that NS5-mediated mechanisms regulating type I IFN susceptibility beyond the K6-STAT2 axis are not recapitulated by NS5 alone. Lastly, we identified the NS5 RdRp domain as the determinant driving NS5-based strain-specific fitness and MxA exclusion in HepaRG cells, and residue 901 was identified as a key regulator of 17D’s enhanced susceptibility to type I IFN.

NS5 RdRp is a critical mediator of YFV RNA replication, but it has never been shown to directly regulate type I IFN susceptibility. Our findings challenge the paradigm that the K6-STAT2 axis is the primary determinant of NS5-mediated evasion of type I IFN responses. They also open avenues for molecular studies to investigate how YFV RdRp regulates susceptibility to type I IFN, potentially revealing novel functions of orthoflavivirus NS5. Inhibition of ISG expression in infected cells seems to be the dominant feature in predicting viral fitness in HepaRG cells, with Sudan featuring more prominent MxA exclusion from infection foci than 17D and other WT strains. This suggests that regulation of susceptibility to type I IFN downstream of the receptor is an important feature of NS5 RdRp-mediated strain-specific fitness differences in HepaRG cells. Furthermore, although RdRp directly regulates the production and dissemination of infectious viral particles, and differences in these processes influence innate immune responses, all strains propagate equally in HepaRG cells in the absence of IFN signaling and our RdRp chimeras abrogate MxA exclusion in infected foci. Collectively, this suggests a model in which the RdRp regulates susceptibility to type I IFN responses downstream of the IFN receptor independently of viral particle production. While non-packaged viral RNA could influence IFN signaling and ISG expression, we also cannot exclude that RdRp could define strain-specific fitness differences by regulating IFN production upstream of the IFN receptor. Future investigations will be needed to comprehensively resolve these mechanisms of immune evasion. Regardless, the fact that RdRp residue L901 is critical in mediating 17D attenuation, while a proline is conserved in this position across Sudan, Asibi and Dakar, is consistent with the strain-specific nature of the mechanism under study and suggests that strain-specific RdRp conformation mediated through a set of residues, rather than a single residue, may drive a gradient of susceptibilities to innate immune responses.

Our study reports HepaRG cells as a scalable platform for identifying determinants of YFV pathogenicity in the liver, which is composed of roughly 80% hepatocytes(51). Unlike 17D, WT YFV strains replicate to high levels in this model, causing widespread hepatocyte death, a hallmark of severe YF. However, while hepatocyte infection and virus-induced death are important facets contributing to hemorrhagic disease in severe cases, YF is a systemic disease involving multiple cell types and tissues beyond hepatocytes and the liver(1, 2, 52–54). Therefore, while HepaRG cells can capture viral determinants of liver virulence at the hepatocyte level, such studies should be complemented with other models to assess how NS5 RdRp regulates type I IFN susceptibility in other human cell types and tissues, such as the skin and lymph nodes. Animal models, albeit scarce, are also critical to define whether NS5 RdRp-mediated regulation of type I IFN susceptibility in hepatocytes can influence the course of clinical disease in susceptible mammals, and how these mechanisms may also influence viral replication in mosquitoes and subsequent transmission.

Robust induction of and heightened susceptibility to type I IFN responses are hallmarks of 17D attenuation, underscored by the association of inherited deficiencies in type I IFN receptor signaling and neutralizing autoantibodies against type I IFNs with severe adverse events following 17D vaccination(55, 56). By leveraging several WT YFV strains to identify common viral determinants of type I IFN susceptibility beyond 17D, our study opens new conceptual and technical avenues for developing live-attenuated vaccines. However, as attenuation does not necessarily translate into potent immunogenicity, future investigations will be needed to define the extent to which the regulation of type I IFN susceptibility by NS5 RdRp, and the resulting impact on viral fitness, is also a determinant of long-lasting immune memory.

This study has several limitations. First, because E has been extensively identified as a determinant of 17D attenuation in other models, HepaRG cells likely skew investigations toward the identification of determinants that are associated with regulating susceptibility to innate immune defenses. Additionally, HepaRG cells are an immortalized cell line and not a primary human hepatocyte; however, the scalable and standardized nature of this model may present a considerable advantage over primary human hepatocytes. Most notably, our study does not resolve the mechanism underlying RdRp-mediated regulation of type I IFN susceptibility and is still limited to a few WT strains (excluding South American strains). While the scale of such investigations places them outside the scope of the present work, our work establishes an initial framework for deepening our understanding of the diversity of mechanisms by which YFV and other orthoflaviviruses evade cell-intrinsic immune defenses.

## MATERIALS AND METHODS

A detailed description of the methods is available in the Supplementary Information.

### Institutional approvals and biocontainment

All work involving YFV growth and infections in this study was performed in the biosafety level 3 (BSL3) facility at the National Emerging Infectious Diseases Laboratories (NEIDL) of Boston University, while strictly adhering to biosafety protocols approved by the Institutional Biosafety Committee (IBC) (Protocol 2443). All personnel involved in handling YFV received the YFV vaccine.

### Cell lines and viruses

Huh7, Huh7.5, HepG2, HEK 293T, and Primary Normal Human Adult Fibroblasts (HDF) were maintained in Dulbecco’s Modified Eagle’s Medium supplemented with 100 units/ mL of penicillin, 100 ug/ mL streptomycin, and 10% v/v (Huh7, Huh7.5, HepG2) or 5% v/v (HDF) heat-inactivated fetal bovine serum. Human hepatocellular carcinoma-derived HepaRG cells were obtained from Biopredic International (Saint-Gregoire, France, MTA: Schlezinger) and maintained in William’s E Medium supplemented with 100 units/ mL of penicillin, 100 ug/ mL streptomycin, 5 μg/ mL human insulin, 24 μg/ mL hydrocortisone-21-hemisuccinate sodium salt and 10% v/v heat-inactivated fetal bovine serum. Differentiated HepaRG cells were maintained in the same medium, with the addition of 1.5% v/v DMSO. Sequences encoding full-length YFV-17D (derived from the sequence of the 17D-204 strain), YFV-Asibi, YFV-Dakar (derived from the DakH1279 strain), and YFV-Sudan (derived from the Sudan 2003 strain) were maintained in the pACNR cloning vector backbone. All viruses were generated using the detailed protocol in Supplementary Methods. YFV BC-7914, ArB 8883, LSF-4, and M 112-4 clinical isolates were kindly provided by Dr. Brandy Russel (Chief Curator, CDC Arbovirus Reference Collection).

### YFV infection in HepaRG cells

Differentiated HepaRG cells were thawed, seeded in 48-well plates at 275,000 cells per well, and maintained in culture for 7 days, with media changes every 2-3 days. On day 8, 100 μL of viral inoculum was added to the cell layers at a specified multiplicity of infection and incubated for 3 hours at 37°C and 5% CO_2_. The inoculum was then replaced with 500 μL of fresh media. Infections were allowed to run for 120 hours. Supernatant was collected for plaque assays, and cell layers were fixed in 10% formalin every 24 hours post-infection.

### Statistical analyses

Each experiment included three technical replicates, and the fitness of every virus and mutant generated in this study was characterized through at least two independent experiments. Statistical analyses for all growth curves were performed using one- or two-way ANOVA with Šidák or Dunnett’s multiple comparison tests, and with strains indicated in figure legends designated as control groups. Dose–response curves for ISRE-luciferase activity were fitted by least-squares nonlinear regression to a normalized variable-slope inhibition model. Hill slopes were compared between proteins by extra sum-of-squares F test. All statistical tests and graphical depictions of results were performed using GraphPad Prism version 10.1.1 software (GraphPad Software, La Jolla, CA).

## ACKNOWLEDGMENTS

This work was supported in part by Boston University/NEIDL start-up funds (to F.D.), a Peter Paul Career Development Professorship from Boston University (to F.D.), and an NIH/NIAID K22 award and associated diversity supplement award (K22AI144050, to F.D.). F.D. was also supported by a Smith Family Foundation Odyssey Award, and Orthoflavivirus research in the Douam Lab is/was also supported by grants of the National Institutes of Health (R01EB038005 and R21AI193648) and a Boston University Kilachand Award. D.K. received support from an NIH T32 Immunology Training Program (T32AI007309) and from a Hartwell Postdoctoral Fellowship awarded by The Hartwell Foundation (55212221). A.E.T. received support from an NIH T32 Immunology Training Program (T32AI007309) and is a current recipient of an NIH/NIAID F31 training fellowship (1F31AI203070). The Ploss lab is supported by supported by grants from the National Institutes of Health R01AI138797, R01AI153236, R01AI146917, R01AI168048, R01AI181664, and U19A171401 (to A.P., https://www.niaid.nih.gov/); Open Philanthropy (to A.P., https://www.openphilanthropy.org/), Fifth Generation, Inc., the Princeton Catalysis Initiative (to A.P., https://pci.princeton.edu/), the Princeton Center for Health and Wellbeing (to A.P., https://chw.princeton.edu/), Princeton University (to A.P., https://www.princeton.edu/). A.P. is a recipient of a Guggenheim Fellowship in Medicine and Health from the John Simon Guggenheim Memorial Foundation. Work in N.J.’s laboratory is supported by the Institut Pasteur, the Centre National de la Recherche Scientifique (CNRS) and the Agence Nationale de la Recherche (ANR). M.S. was supported by a Smith Family Foundation Odyssey Award and Boston University Startup Funds. We thank Brandy Russel (Chief Curator, CDC Arbovirus Reference Collection) for sourcing YFV clinical isolates. We also thank all the Douam Lab, Saeed Lab, and NEIDL members, and members of the Department of Virology, Immunology and Microbiology and the Department of Biochemistry & Cell Biology at Boston University for their constant support and advice. We used Grammarly (Grammarly Inc.) to assist with grammar correction and sentence structure optimization during manuscript preparation.

## AUTHOR CONTRIBUTIONS

**Scott Adams:** Conceptualization, Methodology, Investigation, Formal Analysis, Data Curation, Visualization, Writing – Original Draft, Writing – Review & Editing; **Maxime Chazal**: Investigation, Methodology, Writing – Review & Editing; **Léa Vedramini**: Investigation, Writing – Review & Editing; **Anna Tseng**: Investigation, Methodology, Writing – Review & Editing; **Clairette Kirezi:** Methodology, Writing – Review & Editing; **Devin Kenney**: Investigation, Methodology, Resources, Writing – Review & Editing; **Giulia Unali**: Methodology, Resources, Writing – Review & Editing; **Jiayu Zhang**: Investigation, Writing – Review & Editing; **Elizabeth Chavez**: Investigation, Writing – Review & Editing; **John Connor**: Resources, Methodology, Writing – Review & Editing; **Mohsan Saeed**: Resources, Methodology, Writing – Review & Editing; **Jennifer Schlezinger**: Resources, Methodology, Writing – Review & Editing; **Alexander Ploss**: Resources, Methodology, Writing – Review & Editing; **Nolwenn Jouvenet**: Resources, Methodology, Writing – Review & Editing; **Florian Douam**: Conceptualization, Methodology, Funding Acquisition, Project Administration, Resources, Supervision, Writing – Original Draft, Writing – Review & Editing.

