## Supplementary Materials for "The NS5 polymerase domain of yellow fever virus regulates susceptibility to type I interferon responses in hepatocytes"


#### TABLE OF CONTENTS:


**1. Supplementary Materials and Methods**
**2. Supplementary Figures (4 Figures)**
**3. Supplementary References**

### SUPPLEMENTARY MATERIALS AND METHODS

#### Cell lines

Human hepatocellular carcinoma-derived Huh7.5 (kindly provided by Charles Rice, The Rockefeller University), Huh7, and HepG2 cells (both kindly provided by Mohsan Saeed, Boston University) and Primary Normal Human Adult Fibroblasts (HDFa, ATCC PCS-201-012, Manassas, VA, USA) were cultured in Dulbeco’s Modified Eagle’s medium (DMEM, Thermo Fisher) supplemented with 10% (Huh7.5, Huh7, HepG2) or 5% (HDFa) (v/v) heat-inactivated fetal bovine serum (FBS, Thermo Fisher), 100 units/ mL of penicillin and 100 µg/ mL streptomycin (Thermo Fisher). The penicillin/ streptomycin addition is referred to herein as 1% P/S. Human hepatocellular carcinoma-derived HepaRG cells (kindly provided by Jennifer Schlezinger, Boston University) were cultured in William’s E Medium (Millipore Sigma W4125 10X1L) supplemented with 10% heat-inactivated FBS, 5 µg/ mL human insulin (Thermo Fisher, 12585014), 24 µg/ mL hydrocortisone-21-hemisuccinate sodium salt (Millipore Sigma, H2270), and 1% P/S.

#### Plasmids and cloning

Sequences encoding full-length YFV-17D (derived from the sequence of the 17D-204 strain and kindly provided by Charles Rice), Asibi, DakH1279 (Dakar) and Sudan 2003 (Sudan) (all produced in the Ploss lab) were maintained in the pACNR cloning vector backbone. All plasmids encoding chimeric YFVs were generated by the following strategy: Plasmids receiving inserts were linearized by PCR using PrimeSTAR Max DNA Polymerase Ver.2 (Takara Bio), where genes or DNA fragments targeted for removal were flanked by opposing primers and thus excluded from the PCR product. Inserts were amplified by PCR using the same reagents, ensuring 15bp or Tm ≥ 50°C flanking overlaps between vector and insert. Mutant YFVs harboring single amino acid substitutions were generated by site-directed mutagenesis, using a single primer pair to amplify the entire plasmid while incorporating the desired mutation(s), with 15bp or Tm ≥ 50°C overlaps for assembly. All assemblies (vector/ insert and site-directed mutagenesis PCR products) were homology-based and performed using NEBuilder HiFi DNA Assembly Master Mix (NEB), using the standard protocol provided by the kit. Collectively, this strategy was used to generate pACNR vectors encoding all of the full-length viruses described in this study. For CPER (described below), a sequence serving as the linker fragment, comprised of hepatitis delta virus ribozyme (HDVr), bovine growth hormone polyadenylation signal (BGH-polyA), and cytomegalovirus (CMV) promoter, was maintained in the pCR-Blunt II-TOPO vector. For luciferase assays, pISRE-Luc and pRL-TK Renilla Luciferase (both kindly provided by Nolwenn Jouvenet) were used. Additionally, full-length YFV NS5 sequences harboring a C-terminal 3xFLAG-tag sequence were cloned into pCAGGS expression vectors using the same strategy described above. All primer sequences used for cloning and plasmids generated for this manuscript are available upon request.

#### Generation of YFV stocks by CPER

Recombinant YFVs were generated by adapting a previously described CPER protocol(1). Briefly, full-length YFV genomes and the linker fragment (described above) were amplified by PCR using PrimeSTAR Max DNA Polymerase Ver. 2., where both fragments (genomic and linker) contained overlapping regions of homology for correct orientation of the CMV promoter immediately upstream of the YFV 5’UTR and the HDVr and BGH-polyA sequences immediately downstream of the YFV 3’UTR. The PCR cycling conditions were as follows: 1 cycle of 98°C for 10 s, 30 cycles of 55°C for 2 s followed by 68°C for 2:10 (genomic) or 30 s (linker), and 1 cycle of 68°C for 2:10 (genomic) or 30 s (linker). The resulting PCR products were gel purified using the Macherey-Nagel NucleoSpin Gel and

PCR Clean-up kit. For CPER, .02 pmol each of genomic and linker fragments were added to a 50 µL reaction containing the standard reaction components for PrimeSTAR GXL DNA Polymerase (Takara Bio), using 1 µL of enzyme. The cycling conditions were as follows: 1 cycle of 98°C for 2:00, 25 cycles of 55°C for 15 s followed by 68°C for 4:00, and 1 cycle of 68°C for 4:00. The resulting products were suspended in 500 µL of Optimem, followed by addition of 12 µL of TransIT®-X2 Dynamic Delivery System (Mirus Bio). After a 20-minute incubation period, the transfection mixture was added to 7.5 mL of DMEM (10% FBS, 1% P/S) containing 2 x 10e6 Huh7.5 cells in suspension. Then, 2 mL of the cell mixture was added to each of 4 wells of a 6-well plate. On the same day of transfection, 4×106 (for YFV-17D) or 2×106 (for all other YFVs) Huh7.5 cells were seeded in T-182 flasks, accounting for 1 flask per well of transfected Huh7.5 cells. On the following morning, each one well of transfected Huh7.5 cells were lifted and seeded into one T182 flask (seeded the day before) containing a total volume after seeding of 23 mL of DMEM (10% FBS, 1% P/S). Afterward, virus growth was monitored by the appearance of cytopathic effect (CPE) in the cell layers. Media was collected after CPE was apparent in roughly 20% - 40% of the cell layer. Since YFV is sensitive to inactivation in a low pH environment, and Huh7.5 cells rapidly acidify media as high confluency is approached, in cases where CPE was not apparent before media color change (indicating acidifying conditions), media was changed every 24 hours until CPE was evident, as described above. After collection, the virus-containing media was filtered through a 0.2 µm aPES membrane. Then, the viruses were concentrated by ultracentrifugation at 28,000 RPM and 4°C for 2 h in an Optima L-90K Ultracentrifuge (Beckman Coulter, rotor SW32ti) on a 20% sucrose cushion. The resulting pellets were resuspended in PBS for a 200X concentrated stock.

#### Growth of YFV stocks from isolates

YFV BC-7914, ArB 8883, LSF-4, and M 112-4 clinical isolates were kindly provided by Brandy Russel (Chief Curator, CDC Arbovirus Reference Collection). These stocks were amplified once as follows: Huh7.5 cells were seeded in 6-well plates at 5 x 10e5 cells per well. On the following day, the cells were infected using an MOI = 0.01, and 2 x 10e6 Huh7.5 cells were seeded in T182 flasks. The next day, infected Huh7.5 cells were lifted from 6-well plates and moved to the seeded T182 flasks (1 flask per infected well). The cells were then monitored for CPE, and viruses were harvested and concentrated as described above.

#### Differentiation of HepaRG cells

Proliferating HepaRG cells were expanded at a low passage number prior to differentiation. To start the differentiation process, cells were seeded at a high density (2.7×105 cells/ cm2) in 15 cm dishes. After seeding, media was renewed every 2-3 days for a period of 2 weeks with William’s E Medium (Millipore Sigma W4125 10X1L) containing 10% heat-inactivated FBS (Thermo Fisher), 5 µg/ mL human insulin (Thermo Fisher, 12585014), 24 µg/ mL hydrocortisone-21-hemisuccinate sodium salt (Millipore Sigma, H2270), 20 ng/ mL recombinant human EGF (R&D Systems), 100 units/ mL of penicillin and 100 µg/ mL streptomycin (Thermo Fisher). After the first 2 weeks, the same media described above, except being supplemented with 1% DMSO, were continually renewed every 2-3 days for an additional 2 weeks. At the end of the 4-week total differentiation period, differentiated HepaRG cells were trypsinized, collected, and centrifuged at 300×g and 4°C for 8 minutes. After spinning, supernatant was decanted and the differentiated cells were gently resuspended in William’s E Medium (as above, without rhEGF) containing 50% FBS and 10% DMSO. The cells were counted, frozen down at 3 x 10e7 cells per mL in cryogenic vials at -80°C, and promptly moved to 150°C for storage. For differentiation prior to YFV infection, HepaRG cells were thawed, centrifuged as above, gently resuspended, and seeded in the inner 24 wells of 48-well plates at 2.75 x 10e5 cells in 200uL of media per well. The media used for thawing and maintenance after thawing were William’s E Media, as described above, without rhEGF and containing 1.5% DMSO. The outer wells were filled with 500 uL each of sterile PBS to prevent evaporation during differentiation and viral infection. Cells were stored in an incubator at 37°C with 5% CO2. The next day, an additional 300uL was carefully added to the cells, bringing the total volume to 500 uL. Media was changed every 2 days afterward for 1 week. Cells were infected with YFV on day 8 post-seeding.

#### YFV infections

All infections in this manuscript were performed in 48-well plates using the same layout regardless of cell type, with the central 24 wells used for seeding and PBS supplemented in the outer wells to prevent evaporation from the inner wells. Huh7, HepG2, and HDFs were seeded at 3 x 10e5 cells per well the night prior to infection in DMEM containing 1%P/S and 10% FBS (Huh7 and HepG2) or 5% FBS (HDF). Differentiated HepaRG cells were infected on day 8 post-seeding (described above). For infection of HepaRG cells, viruses were suspended in the same medium that was used for maintenance after thawing differentiated cells. For infections in Huh7, HepG2, and HDFs, viruses were suspended in DMEM containing 10% FBS and 1% P/S. Infections were performed at the MOI indicated above in an infection volume of 100 μL per well and incubated on the cell layer at 37°C and 5% CO2 for 3 h. Afterward, virus-containing media was removed and replaced with fresh media. Since HepG2 and HDF cells tended to overgrow during the 5-day infection period, the concentration of FBS was reduced in the replacement media to 5% for HepG2 and 2% for HDF. Supernatant was collected at the indicated time points post-infection, and cell layers were fixed immediately after supernatant collection in 10% formaldehyde for the required inactivation period. Thus, supernatant was collected at each timepoint from previously undisturbed wells to prevent artificial errors in infectious particle quantification downstream.

#### Ruxolitinib and B18R Treatments

To blunt IFN responses in HepaRG cells, Ruxolitinib (MedChemExpress) was resuspended in the same media used for YFV infections (see above) at a concentration of 5 µM. To blunt type I IFN responses in HepaRG cells, vaccinia virus-derived B18R (MedChemExpress) was resuspended in the same media used for YFV infections. Media containing ruxolitinib or B18R was added immediately after removal of the YFV inocula, and remained on the cells throughout the duration of the experiments.

#### Quantification of infectious particles

Infectious YFV particles were quantified by plaque assays on Huh7.5 cells. Briefly, Huh7.5 cells were seeded at 46,300 cells in 200uL of DMEM (10% FBS, 1% P/S) per well in 48-well plates on the night prior to supernatant addition. 4 wells were plated per sample of supernatant to be quantified. The next morning, each sample of supernatant was diluted 10-fold for a dilution series ranging from 10e-1 through 10e-4. Then, media was removed from the Huh7.5 cells and replaced with the diluted supernatant samples. The supernatant was incubated with the cells at 37°C and 5% $CO_2$ for 3 h. Afterward, supernatant was removed from the cells and replaced with DMEM containing 10% FBS, 1% P/S, and 1% v/v carboxymethylcellulose (prepared from 2% weight/volume carboxymethylcellulose in water, 1,500 cP, Sigma-Aldrich). The cells were then incubated for 4 days without being agitated. On day 4, the media was gently removed by pipetting and replaced with 500 uL of 10% formalin for the required inactivation period. Afterward, formalin was removed and

200uL of 0.5% weight/volume crystal violet (Thermo Fisher) in 20% v/v ethanol (Decon Labs, Inc.) was added to the fixed cell layer for 20 minutes. After removal of crystal violet, the plates were washed gently in a water bath and allowed to air dry. Finaly, plaques were counted on a benchtop light box and quantified using the following equation: PFU/ mL = number of plaques ÷ (media volume × dilution factor).

#### Immunofluorescence assays

All immunofluorescence assays were performed in the same plates used for YFV infections. Formalin was promptly washed from fixed HepaRG layers after the required inactivation period using PBS. Then, 1% Triton-X-100 (LabChem) in PBS was gently added to the cells, which were then incubated on a plate rotator at RT and roughly 60 RPM for 30 min. The detergent was carefully removed, and the cell layers were gently washed 3 times in 500 uL of PBS for 5 minutes per wash. 250uL of blocking buffer containing 3% weight/volume BSA, heat-shock fraction (Sigma-Aldrich) and 0.1% v/v Tween 20 (Thermo Fisher) was then added to the cells and allowed to incubate at RT and 60 RPM on a plate rotator for 1 h. Afterward, rabbit anti-YFV PrM (GeneTex [HL4709]) and mouse anti-MxA (Millipore Sigma, clone M143) were suspended in blocking buffer at 1:600 and 1:500 dilutions, respectively, and 175 μL of this antibody mixture was allowed to incubate on the cell layer overnight at 4°C. The next morning, antibodies were removed and the cell layers were washed 3X for 5 min each in PBS containing 0.1% Tween 20 at RT on a plate rotator at 60 RPM. Alexa Fluor 568 goat anti-rabbit and Alexa Fluor 488 goat anti-mouse secondary antibodies (Thermo Fisher) were suspended in blocking buffer at a 1:500 dilution, and 175 μL of this antibody mixture was allowed to incubate on the cell layers at RT and 60 RPM on a plate rotator for 1 h. The secondary antibodies were then removed, and the cell layers were washed 3X for 5 min each in PBS containing 0.1% Tween 20 at RT on a plate rotator at 60 RPM. Nuclei were stained after addition of 1 ug/ mL Hoechst 33342 (Thermo Fisher) in PBS, allowing for a 15 min incubation period at RT. After removal of the dye, 500 μL of PBS was added to the wells, and plates were imaged directly using the DAPI, GFP, Texas Red, and Trans channels on an EVOS M5000 Imaging System (Thermo Fisher).

#### ISRE-Luc assays

293T cells were seeded in 24-well plates and transfected the following day using TransIT®-293 per the manufacturer’s protocol. The cells were transfected with a mixture of 80 ng of pISRE-Luc, 20 ng of pRL-TK-Renilla, and the pCAGGS NS5 expression vector of interest, at the indicated doses, with empty vector DNA to normalize the total input. 24 h post-transfection, the cells were treated with 250U of universal type-I IFN (PBL Assay Science). 16 h post-treatment, cells were lysed using Passive Lysis buffer (Promega) for at least 15 min, and luciferase activity was measured using the Dual-Glo Luciferase Assay System (Promega) per the manufacturer’s protocol.

#### Western blot

Cells were lysed in Radio-Immunoprecipitation Assay RIPA buffer (Sigma-Aldrich) supplemented with a protease inhibitor cocktail (Roche) for 15 min at 4°C and lysates were clarified by centrifugation at 10,000 x g at 4°C for 15 min. Samples were denatured at 95°C in 1x Protein Sample Loading Buffer (Li-Cor Bioscience) under reducing conditions (NuPAGE reducing agent, Thermo Fisher Scientific). Proteins were separated by SDS-PAGE using NuPage 4-12% Bis-Tris gels (Invitrogen) and transferred to nitrocellulose membranes (Bio-Rad) using a Trans-Blot Turbo Transfer system (Bio-Rad). Membranes were blocked with PBS-0.1% Tween 20 (PBS-T) containing 5% milk and incubated overnight at 4°C with primary antibodies diluted in blocking buffer. Finally, membranes were washed and incubated for 45 min at room temperature with secondary antibodies diluted in blocking buffer and washed again. Images were acquired using an Odyssey CLx infrared imaging system (Li-Cor Bioscience).

#### Statistical Analysis

Each experiment included three technical replicates, and the fitness of every virus and mutant generated in this study was characterized through at least two independent experiments. ISRE-Luc assays were characterized through two (17D NS5 K6R and Sudan NS5 K6R) or three (17D NS5 and Sudan NS5) independent experiments. Statistical analyses for all growth curves were performed using one- or two-way ANOVA with Šidák or Dunnett’s multiple comparison tests, and with strains indicated in figure legends designated as control groups. Dunnett’s test following one-way ANOVA was used for Fig. 3B, with Sudan serving as the control group. Dose–response curves for ISRE-luciferase activity were fitted by least-squares nonlinear regression to a normalized variable-slope inhibition model (GraphPad Prism v.10.6.1). Hill slopes were compared between proteins by extra sum-of-squares F test. All statistical tests and graphical depictions of results were performed using GraphPad Prism version 10.1.1 software (GraphPad Software, La Jolla, CA).

### SUPPLEMENTARY FIGURES

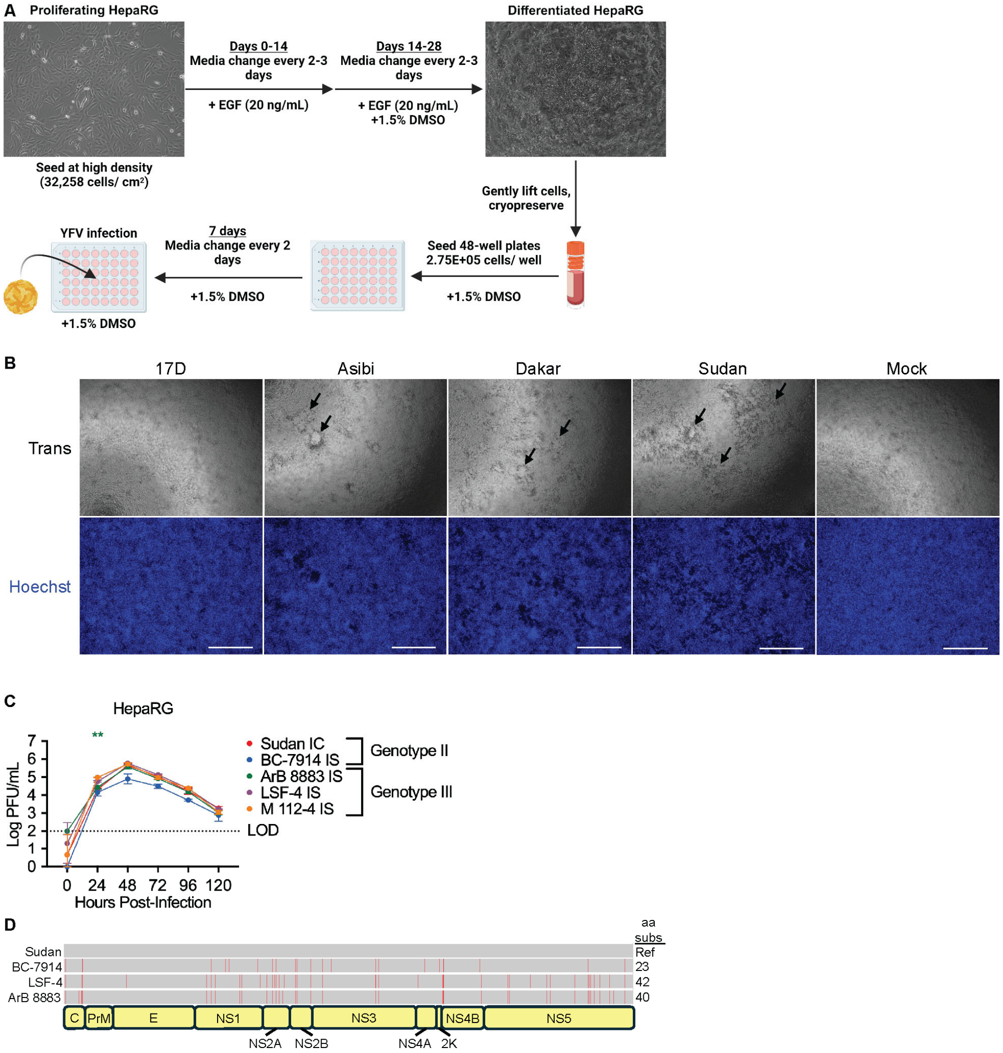


**Fig. S1.** (A) Diagram showing workflow for differentiation of HepaRG cells. (B) Images showing cytopathic effects (black arrows) 120 h post YFV infection in HepaRG cells. Scale bars represent 750 µm. (C) Growth curves showing infectious particle release in supernatants post YFV Sudan, BC-7914, ArB 8883, LSF-4, and M112-4. IC = infectious clone-derived virus. IS = isolate-derived virus. Genotypes are indicated in the key. (D) MSA showing amino acid differences after alignment of the indicated YFV polyproteins for which sequencing info exists, with Sudan serving as the reference sequence. Number of amino acid substitutions relative to Sudan is indicated on the right, with a block diagram delineating protein borders shown below. Two-way ANOVA Dunnett’s multiple comparisons test (****$P \leq 0.0001$, *** $P \leq 0.001$, ** $P \leq 0.01$, * $P \leq 0.05$), with Sudan as the control group (C).

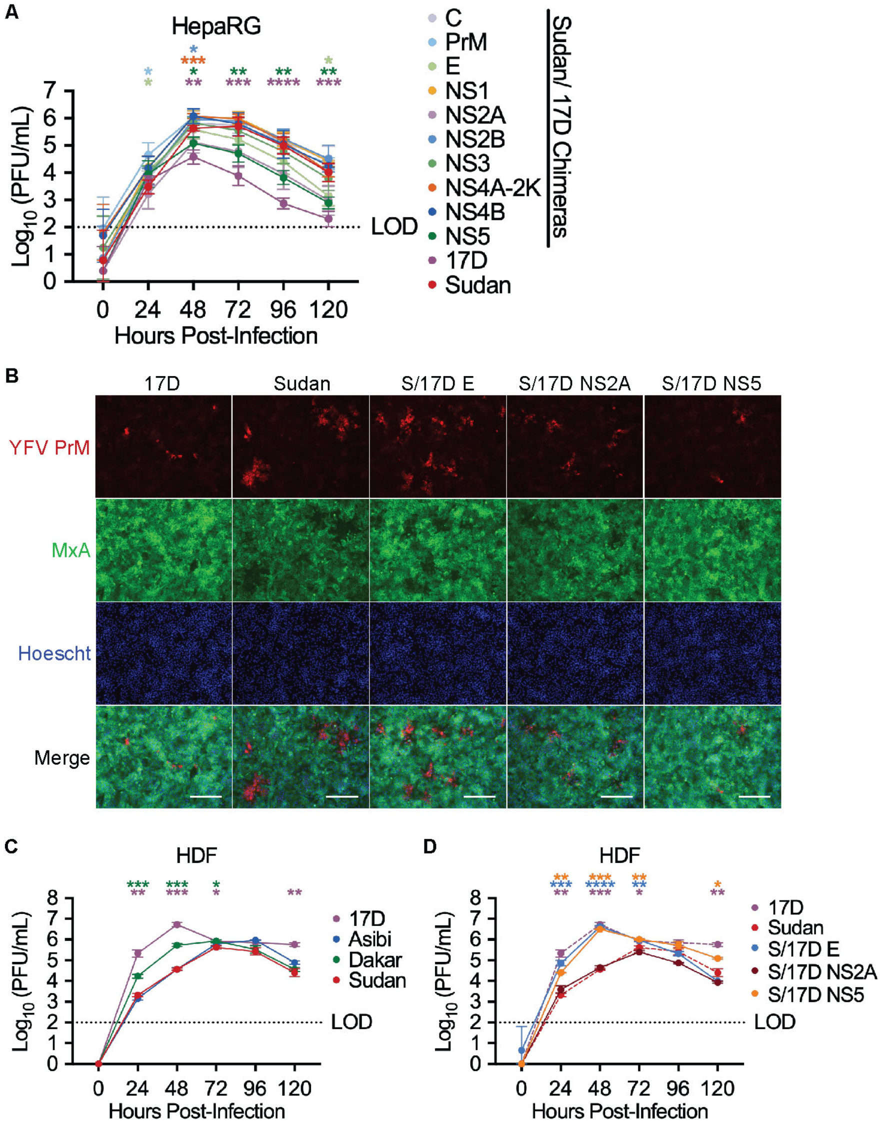


**Fig. S2.** (A) Full growth curve (from Fig. 3B-C) showing quantification of infectious particle release in supernatants of HRG infected with YFV 17D, Sudan, and all Sudan/ 17D chimeric viruses. (B) Immunofluorescence showing representative YFV PrM, MxA, and nuclei (Hoescht) from Fig. 3C at 48 hpi. Scale bars represent 300 µm. (C-D) Growth curves showing quantification of infectious particle release in supernatants of human dermal fibroblasts (HDF) infected with the indicated YFVs. Sudan and 17D growth curves from C are superimposed in D for comparison and statistical purposes. All infections and infectious paricle quantifications for Fig. 3D-G and Fig. S2C-D run in parallel. Two-way ANOVA with Dunnett’s multiple comparisons test (****$P \leq 0.0001$, *** $P \leq 0.001$, ** $P \leq 0.01$, * $P \leq 0.05$), with Sudan (A, C), S/17D NS2A (D), or S/17D NS5 (E) as the control groups.

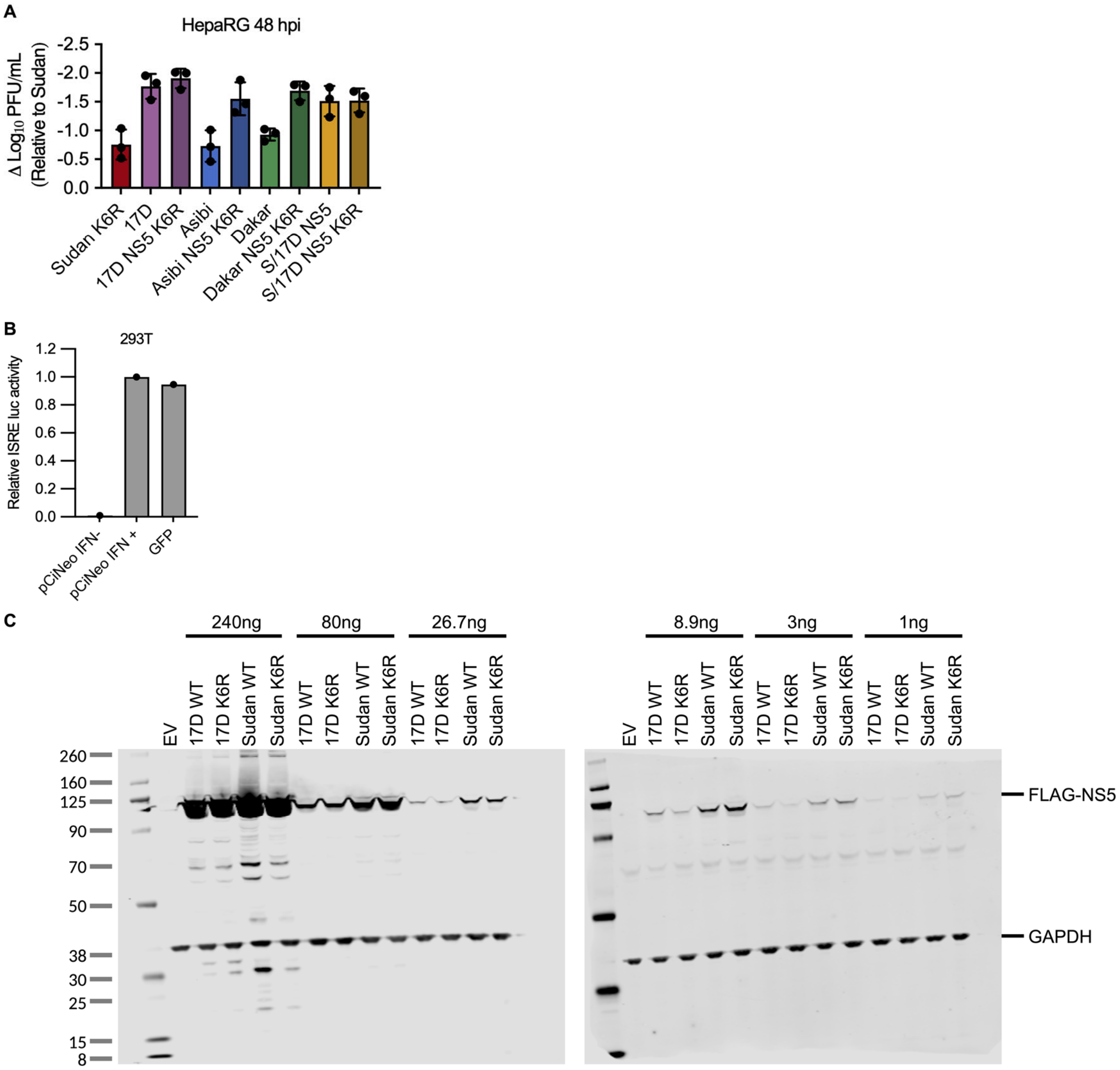


**Fig. S3.** (A) Quantification showing differences in infectious particle release in supernatants of HepaRG cells 48 hpi with the indicated YFVs, relative to cells infected with Sudan. Note the negative scale of the Y-axis. (B) ISRE-Luc assay controls showing ISRE-driven luciferase expression after transfection of a pCiNeo vector, with or without universal type I IFN treatment, and a GFP expression vector with universal type I IFN treatment in HEK 293 cells. Luciferase signal normalized to a Renilla luciferase transfection control. (C) Western blot showing YFV NS5 protein expression 24 h post-transfection of the indicated constructs and quantities and 16 h post-treatment with universal type I IFN in HEK 293 cells.

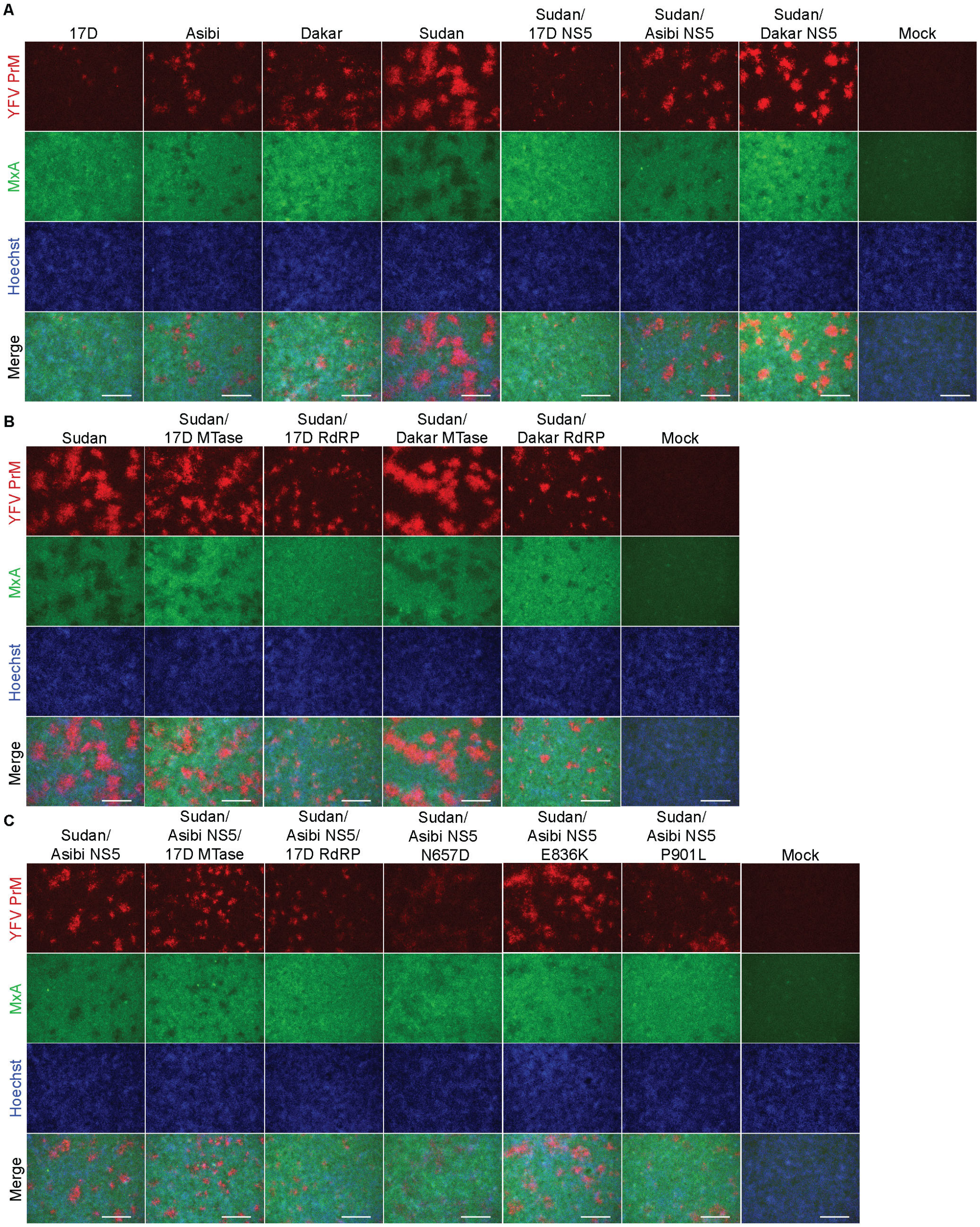


**Fig. S4.** Immunofluorescence showing representative YFV PrM, MxA, and nuclei (Hoescht) 48 hpi in HRG for WT and NS5 chimeric viruses (**A**), Sudan and Sudan/17D/Dakar MTase/RdRP domain mutants (**B**), and Sudan/Asibi NS5, Sudan/Asibi/17D NS5 domain mutants, and Sudan/Asibi NS5 single amino acid mutants (**C**). All images acquired from the same experiment and IF staining procedure. Scale bars represent 750 µm.
